# Sugar beet supports higher survival and reproduction of the SBR disease vector *Pentastiridius leporinus* L. (Hemiptera: Cixiidae) than three alternative host plants

**DOI:** 10.64898/2026.12.14.773816

**Authors:** Djima Koffi, Ilka Vosteen, Pamela Bruno, Michael Rostás

## Abstract

The planthopper *Pentastiridius leporinus* L. (Hemiptera: Cixiidae) is a vector of the bacterial pathogens *Candidatus* Arsenophonus phytopathogenicus and *Candidatus* Phytoplasma solani and has recently become a major agricultural pest in Central Europe. Historically associated with wetland habitats and reed grass (*Phragmites australis*), it has expanded its host range to include sugar beet and winter wheat. These crops are commonly grown in rotation, allowing nymphs to continue feeding on winter wheat roots after sugar beet harvest. More recently, potato (*Solanum tuberosum* L.) has also been reported as a host. Despite its increasing pest status, knowledge of host selection and developmental performance across these plants remains limited. This study examined adult longevity, oviposition, nymphal olfactory responses, and development of laboratory-reared *P. leporinus* on sugar beet, winter wheat, potato, and reed grass. Adults confined to a single host plant lived longest on sugar beet (33-40 days), followed by potato (13-24 days), winter wheat (10-23 days), and reed grass (9-23 days). Females transferred shortly after emergence oviposited exclusively on sugar beet, producing an average of 92.4 ± 8.0 eggs per female. However, females pre-fed on sugar beet for 15 days also laid small numbers of egg batches near roots of other hosts. In dual-choice assays (sugar beet vs. alternative), females laid eggs near all three alternative hosts, but favoured sugar beet overall when data were pooled across pairings. Nymphs developed into adults on all four plants, with approximately twice as many adults emerging from sugar beet as from alternative hosts. Nymphs responded to all four plants in olfactometer assays, although potato elicited fewer responses when all plants were offered simultaneously. These findings identify sugar beet as the most suitable host for the tested planthopper population. We speculate that feeding on sugar beet before dispersing to other crops may facilitate host-range expansion by enabling subsequent oviposition near alternative hosts.

## Introduction

The planthopper *Pentastiridius leporinus* L. (Hemiptera: Cixiidae) has a Palearctic distribution, spanning Europe, North Africa, the Near East, and Central/East Asia (Anufriev & Emeljanov, 1988). Adults feed on reed grass (*Phragmites australis* (Cav.) Trin. ex Steud.) near rivers or in brackish and ruderal ecosystems (Anufriev & Emeljanov, 1988; Gatineau et al., 2002). However, nymphal ecology remained obscure until the 1990s, when *P. leporinus* was first reported as a pest insect on sugar beet (*Beta vulgaris* L.) in eastern France (Richard-Molard et al., 1995). In early summer, adults start migrating into sugar beet fields, where females oviposit into the soil. The nymphs feed belowground on sugar beet roots and after harvest on subsequent crops such as winter wheat (*Triticum aestivum* L.) or barley (*Hordeum vulgare* L.) (Pfitzer et al., 2024). Nymphs overwinter in the soil. They do not appear to enter an obligate diapause, but low temperatures restrict their movement, and nymphs are found more often in deeper layers when topsoil temperatures fall below approximately 5.6 °C and they return to the topsoil at about 9 °C (Behrmann et al., 2022). The nymphal stage is completed by May (Bressan, 2014), and adults emerge at the end of spring and migrate to sugar beet fields, where they oviposit until September (Behrmann et al., 2022).

After establishing in sugar beet and spreading from France to other Central European countries including Germany, *P. leporinus* has more recently been found in potato (*Solanum tuberosum* L.) and other vegetable crops such as carrot (*Daucus carota* L.) (Behrmann et al., 2021, 2023; Therhaag et al., 2024; Lang et al., 2025; Witczak et al. 2025). Although potato can support nymphal development and pathogen transmission (Behrmann et al., 2023; Therhaag et al., 2024), prior studies did not establish whether *P. leporinus* can reproduce on potato independently of sugar beet or depends on prior feeding on sugar beet.

The insect, with its piercing-sucking mouthparts, does not cause significant feeding damage in the reported crops, but it transmits two plant pathogens: the γ-proteobacterium *Candidatus* Arsenophonus phytopathogenicus (*C*Ap) and the phytoplasma *Candidatus* Phytoplasma solani (*C*Ps). *C*Ap causes syndrome ‘basses richesses’ (SBR) in sugar beet, often in co-infection with *C*Ps, and is associated, alone or together with CPs, with bacterial potato tuber wilt (BPW) in potato (Lang et al., 2025). SBR reduces sugar content and biomass, resulting in significantly reduced sugar yield, while BPW can result in smaller and softer tubers, browning of the vascular ring and decreased sugar content of the tubers (Lang et al., 2025). Both pathogens are acquired from and transmitted to plants during phloem feeding by the insect (Gatineau et al., 2002; Bressan et al., 2012; Behrmann et al., 2023).

Because *P. leporinus* now occurs in several crops, understanding how host plant and feeding history shape its survival and reproduction is essential for developing sustainable management practices. Sugar beet is the principal host in the field, winter wheat sustains nymphs after sugar beet harvest, and potato and reed grass are further plants on which the insect occurs. Their relative suitability, however, has not been compared under the same conditions. We therefore compared the performance of *P. leporinus* on sugar beet, potato, winter wheat and reed grass. Specifically, we (i) measured adult longevity and oviposition, (ii) tested whether prior feeding on sugar beet allows oviposition near alternative hosts, (iii) assessed oviposition preference when sugar beet and an alternative host were offered together, and (iv) compared nymphal survival, adult emergence and belowground host choice.

## Materials and methods

### Insects

The planthoppers used in this study originated from a laboratory colony of *P. leporinus* established in 2020 at the Division of Agricultural Entomology, University of Göttingen, Germany. The initial population was collected from sugar beet fields near Neckarsulm, Germany, as described by Pfitzer et al. (2022). Since establishment, all developmental stages of *P. leporinus* have been continuously reared on sugar beet plants for several generations under laboratory conditions.

Rearing followed the procedure developed in the Division of Agricultural Entomology and described by Pfitzer et al. (2022). Adult insects were maintained in rearing tents and fed potted sugar beet plants. Females oviposited into the soil of the potted plants. Eggs were collected weekly and transferred to egg-rearing boxes, where hatching occurred. Nymphs were subsequently reared on sugar beet roots, with food replaced weekly, until they reached the fifth instar (L5). These late-instar nymphs were then transferred to pots containing sugar beet plants with a clay layer on the soil surface. The new generation adults emerging from these pots were collected and transferred to new rearing tents containing sugar beet plants for further maintenance.

### Plant material

Seeds of sugar beet (*Beta vulgaris*, var. Vasco) and winter wheat (*Triticum aestivum*, var. Dekan) were obtained from KWS SAAT SE & Co. KGaA. Seed tubers of potatoes (*Solanum tuberosum*, var. Belana) were obtained from Biolandhof Müller-Oelbke GbR, Etzentborn, and reed plants (*Phragmites australis*) were collected near the River Wipper close to Gernrode, Germany (51°23’14.0“N 10°25’16.8“E). Sugar beet and winter wheat were sown individually, potatoes were planted as single tubers, and reed plants were propagated from rhizome cuttings (5-10 cm), with one plant per pot (54 holes, 3.5 cm diameter). Plants were grown for eight weeks in the greenhouse (16L:8D of HPS 400 watts PHILIPS Light type) at temperatures ranging between 20 to 35 °C. Plants used in experiments with nymphs were grown in transparent polystyrene cylinders (170 mL; diameter: 4.8 cm; height: 10.4 cm; Zuchtgläschen, K-TK e.K., Retzstadt, Germany). The substrate consisted of potting soil (Fruhstorfer Einheitserde Typ P) and sand mixed at a ratio of 3:1. Plants were fertilized weekly with a 1 g/L solution of Hakaphos® Blau 15-10-15(+2) (Compo Expert GmbH, Münster, Germany).

### Effects of nymphal and adult host plants on adult survival and reproduction

Two experiments were conducted to assess how nymphal and adult host plant affected the longevity and oviposition behavior of adult *P. leporinus*. The first experiment compared adult performance on four host plants following a common nymphal rearing history: nymphs were maintained on sugar beet roots until adult emergence, as described above. The second experiment examined whether adult performance differed when third-instar nymphs were transferred from sugar beet to winter wheat roots and maintained on winter wheat until adult emergence. In both experiments, one female and two males were placed together on a single eight-week-old plant of potato, winter wheat, reed grass, or sugar beet one day after adult emergence and maintained until death. The substrate surface in each pot was covered with a 1.5-cm-thick foam disc to provide a sheltered oviposition site beneath the disc. Plants were enclosed in transparent, microperforated polypropylene bags (25 × 38 cm; Brötchenbeutel genadelt, Nette GmbH, Göttingen, Germany). Oviposition was checked daily, and eggs were counted under a stereomicroscope (Wild M3Z, Heerbrugg, Switzerland). The total number of egg batches per female, the number of eggs per batch, and the total number of eggs per female were recorded, together with the pre-oviposition period and adult longevity. Both experiments were conducted in a controlled-environment room (16L:8D photoperiod, light intensity: 130 μmol m^-2^ s^-1^, temperature: 20 ± 2 °C), each in three temporal blocks with 10 replicates per adult host species per block.

### Effect of prior sugar beet exposure on adult survival and reproduction

Adult *P. leporinus* may disperse from infested sugar beet fields to nearby alternative host plants. To assess the effects of prior sugar beet feeding on adult longevity and oviposition, newly emerged adults (1 female, 2 males) were maintained on potted sugar beet plants for 1, 10, or 15 days before transfer to test host plants (potato, winter wheat, reed grass, and sugar beet as control). The experimental setup followed the procedures described above, with two temporal blocks and 10 replicates per plant species per block.

### Dual-choice oviposition bioassay

To assess oviposition preferences when sugar beet and an alternative host were simultaneously available, adult *P. leporinus* were offered sugar beet paired with potato, winter wheat, or reed grass. Each insect-rearing tent (60 × 60 × 60 cm; mesh size 150 µm; BugDorm-BD2F120, MegaView Science Co., Ltd., Taiwan) contained three sugar beet plants and three plants of one alternative host species, with plant positions randomized within each tent. Given the short adult lifespans on potato, winter wheat, and reed grass and the observation that females required more than two weeks to develop eggs, adults were maintained on sugar beet for 10 days after emergence before being released into the tents. Each tent received 20 females and 10 males. The experiment was conducted in two temporal blocks, with three replicates per host-plant combination in each block. Oviposition was recorded weekly, and dead adults were counted and removed from the tents daily until all adults had died.

### Survival of nymphs on different host plants

Nymphal survival on the four host plants was monitored by releasing 30 second-instar nymphs onto the soil surface of pots, each containing a single plant (10 replicates per plant species). To prevent nymphs from escaping through the drainage holes, the base of each pot was lined with a 2 cm layer of sand, and the top was covered with microperforated transparent plastic foil. Nymphs were counted every two weeks for 12 weeks, under the same environmental conditions as described above. Adult emergence was recorded from week 14 onwards until no further adults emerged. Nymphs were found mainly between the pot wall and the substrate, where they fed on secondary roots, or on the soil surface. At each census, the plant was gently removed from the pot, and nymphs were collected from the soil and the pot wall into a tray, where living individuals were counted. After counting, living nymphs were returned to the soil surface of the replanted pot.

### Nymphal host choice in a belowground olfactometer

Belowground behavioural responses of third-instar *P. leporinus* nymphs to host plants were investigated using a four-arm glass olfactometer (Rostás et al., 2015). The olfactometer consisted of a central chamber connected to four arms. The central chamber contained expanded clay, and each plant-containing arm was filled with 125 mL of expanded clay (2–4 mm diameter; Pflanzgranulat, Greenworld, Stuttgart, Germany). Nymphs could move between the central chamber and the arms and had direct access to the plant roots. For each replicate, 10 nymphs were released into the central chamber. The olfactometer was covered with black fabric to maintain darkness belowground, while the aboveground parts of the plants remained uncovered.

Two series of experiments were conducted. In the four-choice experiment, one eight-week-old plant of sugar beet, potato, winter wheat, and reed grass was placed in a separate arm of the olfactometer to assess nymphal migration towards each host species. A total of 25 replicates were conducted. In the pairwise host comparisons, sugar beet was paired with each alternative host species using the same four-arm olfactometers, with the two remaining arms left empty as controls. Each host pairing was tested in 20 replicates. All assays lasted 24 h.

After each assay, shoots were cut at the substrate surface, and root systems were carefully recovered, washed with tap water, air-dried for 1 h under laboratory conditions, and weighed individually. The mass of each root system was paired with the number of nymphs recovered from the corresponding arm to examine the relationship between root mass and nymphal distribution. Root mass and nymphal distribution were also compared among host species.

CO₂ concentrations in the olfactometer arms were measured using a CARBOCAP GM70 meter (Vaisala, Helsinki, Finland), following Slonka et al. (2024) with minor modifications. Before each measurement, the sensor was equilibrated to ambient CO₂ concentrations and then inserted into an olfactometer arm. Measurements continued until the CO₂ concentration reached a maximum and subsequently declined to a minimum. The maximum and minimum concentrations were recorded, together with the times at which they occurred. After each measurement, the probe was withdrawn and allowed to re-equilibrate to ambient conditions. A total of 15 replicates per treatment were analysed. After each experiment, the glass olfactometers were rinsed with tap water, cleaned with acetone, and heated at 180 °C for 3 h to minimize volatile carry-over.

### Data analysis

Statistical analyses of adult life span (1 female, 2 males per replicate) were performed using generalized linear mixed-effects models (glmm) with a Gamma distribution and a log-link function (glmmTMB package), incorporating host plant species and insect sex as fixed effects and cage as a random factor. To account for heteroscedasticity across host plants, the dispersion parameter was explicitly modeled as a function of the plant species (dispformula = ∼ Plant). Adult female survival was visualized using Kaplan-Meier curves, and overall differences among host plant species were evaluated using log-rank tests, followed by pairwise comparisons with Holm’s sequential Bonferroni correction. To analyze the number of eggs batches and total number of eggs laid per female on a single host plant, zero-inflated glms with truncated Poisson distribution were used. To evaluate the proportion of replicates in which eggs had been laid, a binary glm was used, while the average number of eggs per batch was tested with an ANOVA. Pre-oviposition period was analyzed with a glm with generalized poisson distribution to account for overdispersion.

To assess oviposition preferences, an Oviposition Preference Index (OPI) was calculated for each replicate as (Eggs_Sugar beet – Eggs_Alternative) / Eggs_Total. A linear model (lm) was used to confirm that OPI values did not differ significantly among the three alternative host plant species (Type-II ANOVA). Afterwards, data were pooled across all assays, and a global intercept-only linear model was applied to test whether the overall preference for sugar beet significantly deviated from zero.

The number of nymphs that selected the different arms of the four-arm olfactometer was analyzed using a generalized linear mixed-effects model (glmm) with a COM-Poisson distribution and a log-link function (glmmTMB package). Plant species was included as the explanatory fixed factor, while replicate was treated as a random effect; in two-choice situations, empty arms were included in the model layout alongside the two tested plant species. Significance of the fixed effect was evaluated via a likelihood-ratio test using single-term deletions (drop1 function with a chi-square test statistic).

Nymph mortality per two-week interval was analysed using a generalized linear mixed model (glmm) with a Beta-binomial distribution and a logit link function via the glmmTMB package in R. The response variable was modelled as a two-column matrix using the cbind() function, contrasting the number of newly dead nymphs against the number of surviving nymphs within each time interval. A constant zero-inflation component (ziformula = ∼ 1) explicitly accounted for the high number of replicates without any mortality during the last two intervals, and individual plants served as a random intercept for repeated measurements. Data rows with zero remaining individuals (n = 0) were removed prior to model fitting to ensure numerical stability. Global significance of fixed effects was evaluated using Type-III Wald Chi-Square Tests from the car package with factor coding switched to sum contrasts.

For all statistical analyses except the survival analysis, model assumptions of residual normality, homoscedasticity, and the absence of outliers were verified using the DHARMa package by visually inspecting residual diagnostic plots backed by the package’s built-in non-parametric significance tests. Analysis of deviance tables (Type-II or Type-III Wald chi-square tests) along with post-hoc pairwise comparisons (emmeans package) were used to evaluate significance of glm and glmm if not stated differently. Post-hoc pairwise comparisons were conducted using the emmeans package for linear and generalized mixed models, and via the Holm-Sidak method for survival analyses, both applying appropriate p-value adjustments for multiple testing.

## Results

### Effects of nymphal and adult host plants on adult survival and reproduction

Host plant significantly affected the lifespan of *P. leporinus* adults reared on sugar beet as nymphs and transferred to the experimental plants one day after emergence (glmm: χ^2^ = 471.625; P < 0.001). Mean adult lifespan was 33 days on sugar beet, compared with 13 days on potato and less than 10 days on winter wheat and reed grass (Table 1A). Females lived significantly longer than males (glmm: χ^2^= 99.526; P < 0.001), and the difference between the sexes was greater on sugar beet than on the other hosts, as indicated by a significant host plant species × sex interaction (glmm: χ^2^ = 14.37; P = 0.002). Females oviposited only on sugar beet, with a mean pre-oviposition period of 17.4 days and a mean of 92.4 eggs per female distributed among 2.1 egg batches (Table 1A).

**Table 1:** Adult lifespan and reproductive performance of *P. leporinus* after 1 (A), 10 (B), or 15 days (C) of feeding on sugar beet. Adults were then assigned to sugar beet, potato, winter wheat, or reed grass. Total adult lifespan includes the initial feeding period on sugar beet and is reported for both sexes combined and for females and males separately. Reproductive measures are the pre-oviposition period, number of egg batches per female, and total number of eggs per female. Values are means ± SE. Within a row, different letters indicate significant differences among post-transfer host plants (P≤0.05). Asterisks beside female lifespan values indicate a significant difference between females and males on the same post-transfer host plant.

| **Duration of initial feeding on sugar beet** | **Sugar beet** | **Potato** | **Winter wheat** | **Reed grass** | **Statistics** |
|---|---|---|---|---|---|
| **One day** |  |  |  |  | **One day** |
| Total adult lifespan (days) | 33.2 ± 1.5 a | 13.0 ± 0.5 b | 9.6 ± 0.3 c | 9.0 ± 0.3 c | Host plant: χ<sup>2</sup>= 471.63; P < 0.001 |
| Females (n = 30) | 43.4 ± 2.3* | 16.3 ± 1.0* | 10.7 ± 0.4 | 10.2 ± 0.5 | Sex: χ² = 99.53; P < 0.001 |
| Males (n = 60) | 28.1 ± 1.5 | 11.4 ± 0.5 | 9.1 ± 0.3 | 8.5 ± 0.3 | Host plant x sex: χ² = 14.37; P < 0.002 |
| Pre-oviposition period (days) | 17.4 ± 1.2 | n/a | n/a | n/a |  |
| Egg batches | 2.1± 0.2 | 0 | 0 | 0 |  |
| Total no. eggs | 92.4 ± 8.0 | 0 | 0 | 0 |  |
| **10 days** |  |  |  |  | **10 days** |
| Total adult lifespan (days) | 36.6 ± 3.9 a | 18.5 ± 1.5 b | 17.8 ± 0.3 b | 18.0 ± 0.3 b | Host plant: χ² = 289.83; P < 0.001 |
| Females (n = 20) | 40.0 ± 2.8* | 20.4 ± 0.4* | 18.6 ± 0.4* | 19.0 ± 0.4* | Sex: χ² = 41.05; P < 0.001 |
| Males (n = 40) | 34.9 ± 1.8 | 17.5 ± 0.3 | 17.4 ± 0.3 | 17.5 ± 0.3 |  |
| Pre-oviposition period (days) | 17.2 ± 2.7 | n/a | n/a | n/a |  |
| Egg batches | 1.75 ± 0.3 | 0 | 0 | 0 |  |
| Total no. eggs | 80.9 ± 10.3 | 0 | 0 | 0 |  |
| **15 days** |  |  |  |  | **15 days** |
| Total adult lifespan (days) | 39.9 ± 1.1 a | 24.7 ± 0.3 b | 22.9 ± 0.3 c | 22.9 ± 0.3 c | Host plant: χ² = 783.19, P < 0.001 |
| Females (n = 20) | 48.5 ±1.5* | 26.5 ± 0.5* | 24.6 ± 0.4* | 24.3 ± 0.4* | Sex: χ² = 145.90; P < 0.001 |
| Males (n = 40) | 35.6 ± 0.7 | 23.9 ± 0.3 | 22.1 ± 0.2 | 22.1 ± 0.2 | Host plant x sex: χ² = 26.85; P < 0.001 |
| Pre-oviposition period (days) | 18.3 ± 0.2 a | 16.4 ± 0.2 bc | 16.0 ± 0.2 b | 18 ± 0.3 ac | χ<sup>2</sup> = 20.33, P < 0.001 |
| Egg batches | 1.8 ± 0.2 a | 0.6 ± 0.1 b | 0.5 ± 0.1 b | 0.7 ± 0.1 b | χ<sup>2</sup> = 31.30, P < 0.001 |
| Total no. eggs | 87.3 ± 8.3 a | 20.6 ± 4.4 b | 14.8 ± 3.5 b | 18.9 ± 3.5 b | χ<sup>2</sup> = 827.37, P < 0.001 |

Adults transferred from sugar beet to winter wheat as third-instar nymphs also lived longest on sugar beet after emergence. Mean adult lifespan was 28.8 days on sugar beet, compared with 8.2 days on potato, 6.8 days on winter wheat, and 6.4 days on reed grass (glmm: χ^2^ = 166.374, P <0.001, Fig. 1). Females lived significantly longer than males (glmm: χ^2^ = 33.822, P <0.001). Females oviposited only on sugar beet, laying a mean of 94.1 ± 14.9 eggs per female.

**Figure 1:**
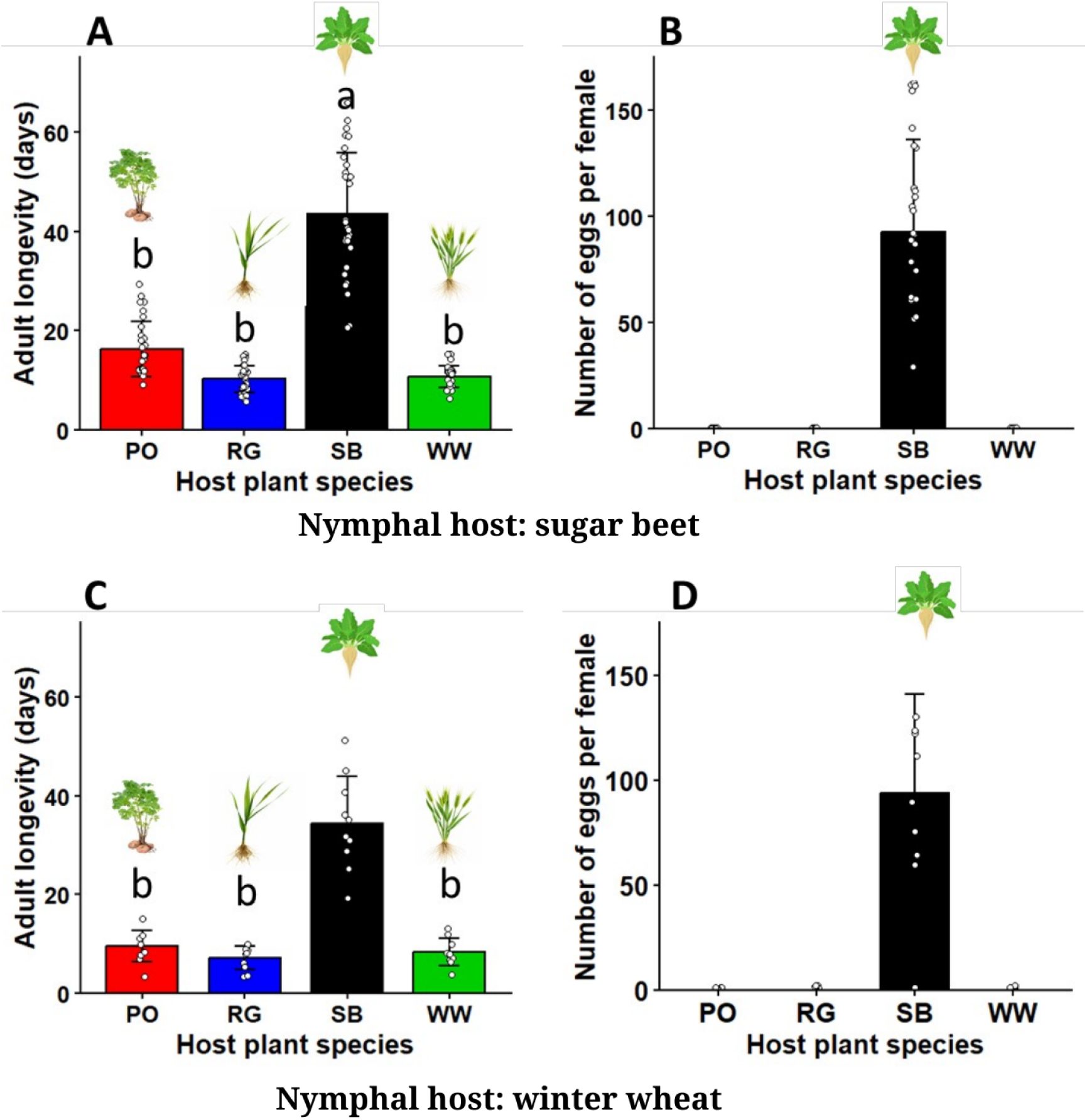
Longevity (mean ± SE: A, C) and oviposition (mean ± SE: B, D) of adult female *P. leporinus* reared as nymphs on sugar beet (A, B) or winter wheat (C, D). Each 1-day-old female was placed with two males on one of four test plants: potato (PO), reed grass (RG), sugar beet (SB), or winter wheat (WW). Data were analyzed using generalized linear mixed models. Within each panel, different letters indicate significant differences among plant treatments. Eggs were laid only on sugar beet.

### Effect of prior sugar beet exposure on adult survival and reproduction

After 10 days of feeding on sugar beet, adults transferred to potato, winter wheat, or reed grass had shorter total lifespans than those transferred to sugar beet (glmm: χ^2^ = 289.829; P <0.001). Females lived significantly longer than males overall (glmm: χ^2^ = 41.052; P < 0.001), but no females oviposited on the three alternative hosts (Table 1B).

After 15 days of feeding on sugar beet, adults transferred to alternative hosts likewise had shorter total lifespans than those transferred to sugar beet (glmm: χ^2^ = 783.193; P <0.001). Females again lived significantly longer than males overall (glmm: χ^2^ = 145.896; P < 0.001) with the greatest difference between the sexes on sugar beet (glmm: χ^2^ = 26.849; P < 0.001). Unlike females transferred after 10 days, females transferred after 15 days also oviposited on the alternative hosts. Oviposition occurred in 65% of reed grass replicates, 60% of potato replicates, and 50% of winter wheat replicates, compared with 95% of sugar beet replicates (glm: χ^2^ = 12.41, P = 0.006).

Interestingly, most females that oviposited on potato and winter wheat laid their eggs one day after transfer, whereas most females that oviposited on sugar beet and reed grass began laying three days after transfer (glm: χ^2^ = 20.333, P < 0.001) (Table 1C). Females laid only one egg batch on each alternative host, compared with up to three batches on sugar beet. Mean batch size was 34.3 ± 3.4 eggs on potato, 29.5 ± 2.2 on winter wheat, and 29.0 ± 2.2 on reed grass, compared with 52.0 ± 2.2 on sugar beet (ANOVA: F_3,50_ = 21.79, P < 0.001).

Survival of *P. leporinus* females differed significantly among the four host plants at all three ages tested (log-rank tests: 1-day-old females, χ^2^= 107.47; 10-day-old females, χ^2^ = 51.40; 15-day-old females, χ^2^ = 69.98; all P < 0.001; Fig. 2A–C). Sugar beet supports better survival compared with the other three host plants on which survival was similar (Fig. 2A–C).

**Figure 2:**
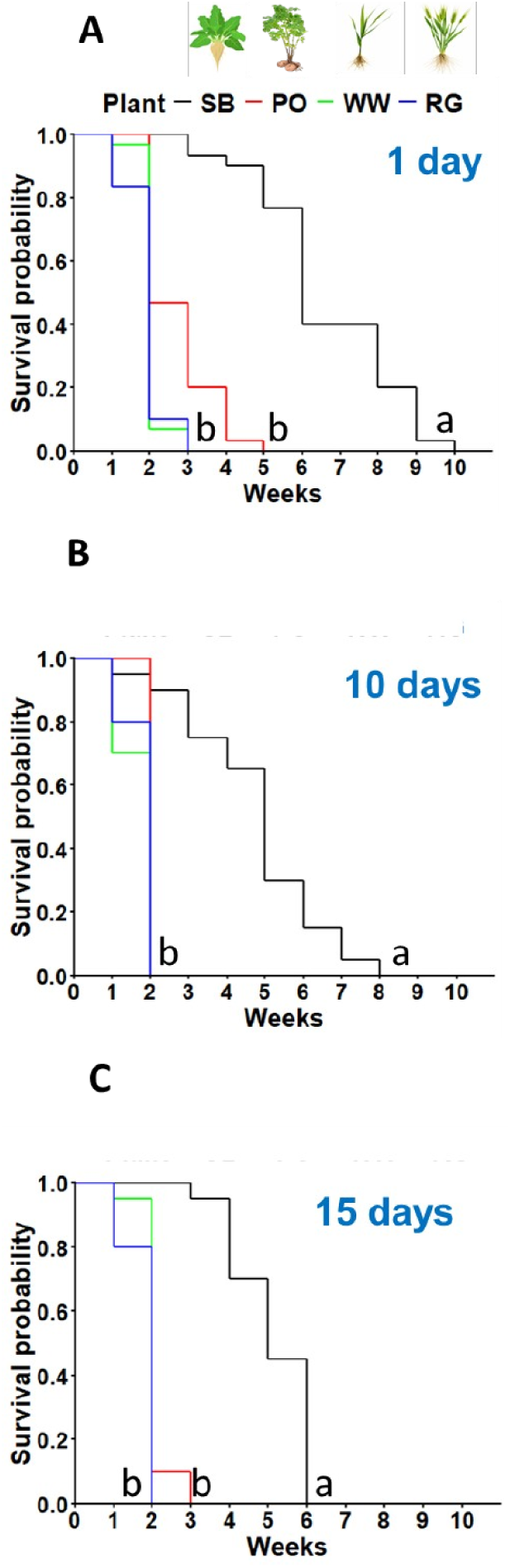
Kaplan–Meier survival curves for adult female *P. leporinus* transferred to sugar beet (SB), potato (PO), winter wheat (WW), or reed grass (RG) after feeding on sugar beet for 1 (A), 10 (B), or 15 days (C). In all three pre-feeding groups, survival was higher on sugar beet than on the other test plants (P<0.001 in each panel).

### Dual-choice oviposition bioassay

The presence of sugar beet ensured that most of the initially introduced adults (20 females and 10 males) survived the pre-oviposition period and 11 to 18 egg batches were found per tent. Egg batches were always found both on sugar beets and the alternative hosts (potato, winter wheat or reed grass), but across all alternative host plant, more egg batches were laid on sugar beet as indicated by positive oviposition preference indices (OPIs). A test across all plant combinations reveals that OPIs differ significantly from zero, meaning that sugar beet is preferred over the alternative plant (lm: t = 3.06, P = 0.007). Oviposition choice did not differ between the tests with different alternative hosts (ANOVA: F_2,15_ = 0.005, P = 0.995; Fig. 3).

**Figure 3:**
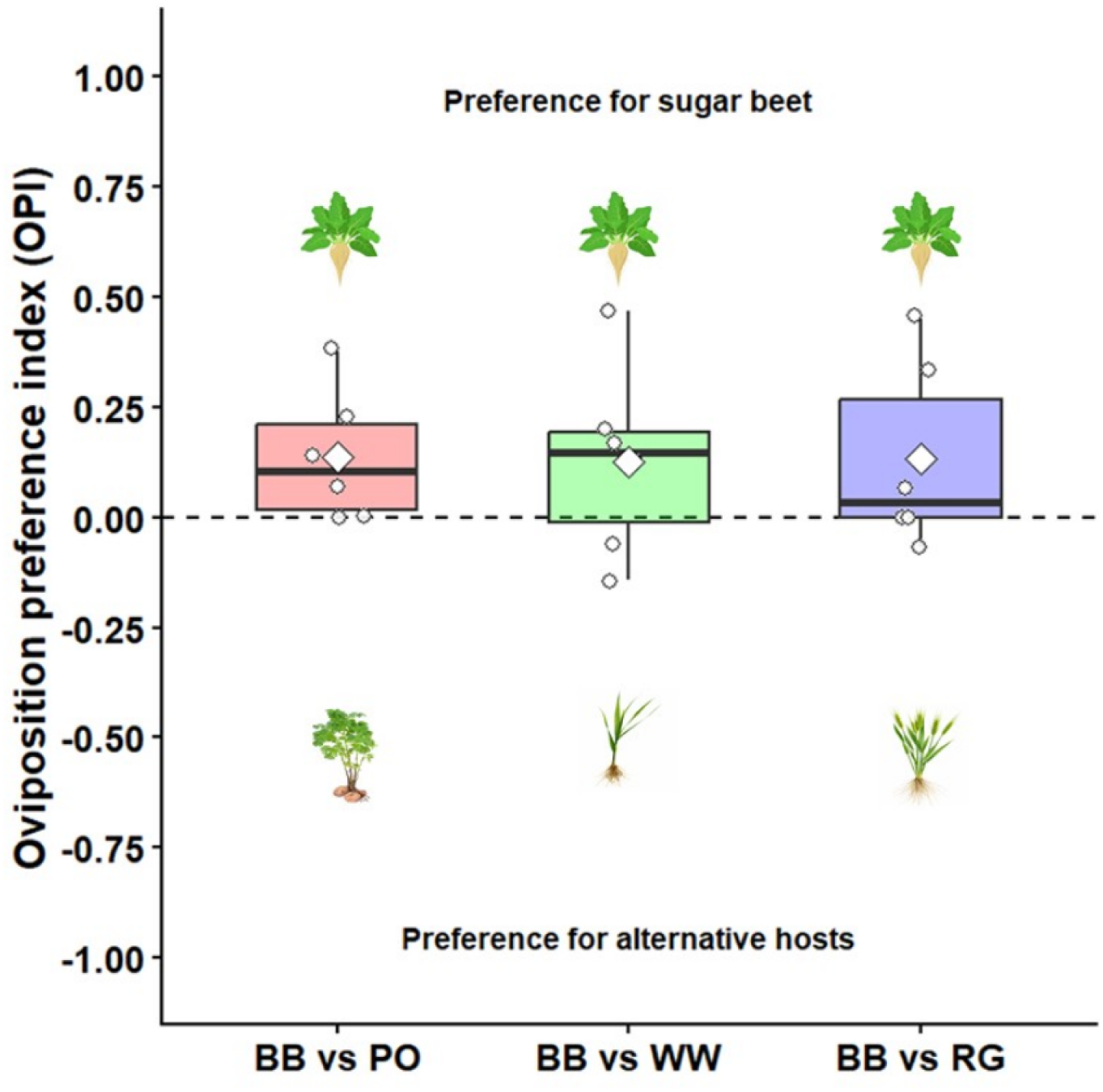
Oviposition preference of *P. leporinus* in dual-choice tent assays pairing sugar beet (SB) with potato (PO), winter wheat (WW), or reed grass (RG). Each pairing was replicated in six tents. Each tent contained three plants of each species and received 20 females and 10 males. Eggs were laid in the soil surrounding the plants. Positive oviposition preference index (OPI) values indicate more eggs in pots with sugar beet, negative values indicate more eggs in pots with the alternative plant, and zero (dashed line) indicates equal egg numbers. Colored points represent individual tents, horizontal lines within boxes indicate medians, and white diamonds indicate means. OPI did not differ significantly among the three plant pairings (ANOVA: F_2,15_ = 0.005, P = 0.995). Thus, data from the different host plant combinations were pooled for further analysis. Across all host plant combinations, OPIs differed significantly from zero and the positive value indicates a preference for sugar beet over the alternative hosts (lm: t = 3.06, P = 0.007).

### Survival of nymphs on different host plants

Nymphal mortality per two-week interval differed in some intervals between the different host plant species (glmm – host plant: χ^2^ = 17.65, P < 0.001; interval: χ^2^ = 114.26, P < 0.001; host plant x interval: χ^2^ = 57.23, P < 0.001, Fig 4A). Nymphal mortality was strongly increased on potato (40%), reed grass (38%) and winter wheat (29%) as compared to sugar beet (12%) during the two weeks interval after the nymphs had been transferred to the new hosts. No differences in mortality rate between the different hosts plants were observed in the following four weeks, while in the interval six to eight weeks after transfer of nymphs, nymphal mortality was again higher on potato (50%), reed grass (27%) and winter wheat (38%) as compared to sugar beet (10%). No differences were observed in the remaining four weeks of the experiment. These differences in nymphal survival resulted in a higher proportion of emerging adults from sugar beet than the other three host plants (glm: χ^2^ = 31.02, P < 0.001, Fig. 4B).

**Figure 4:**
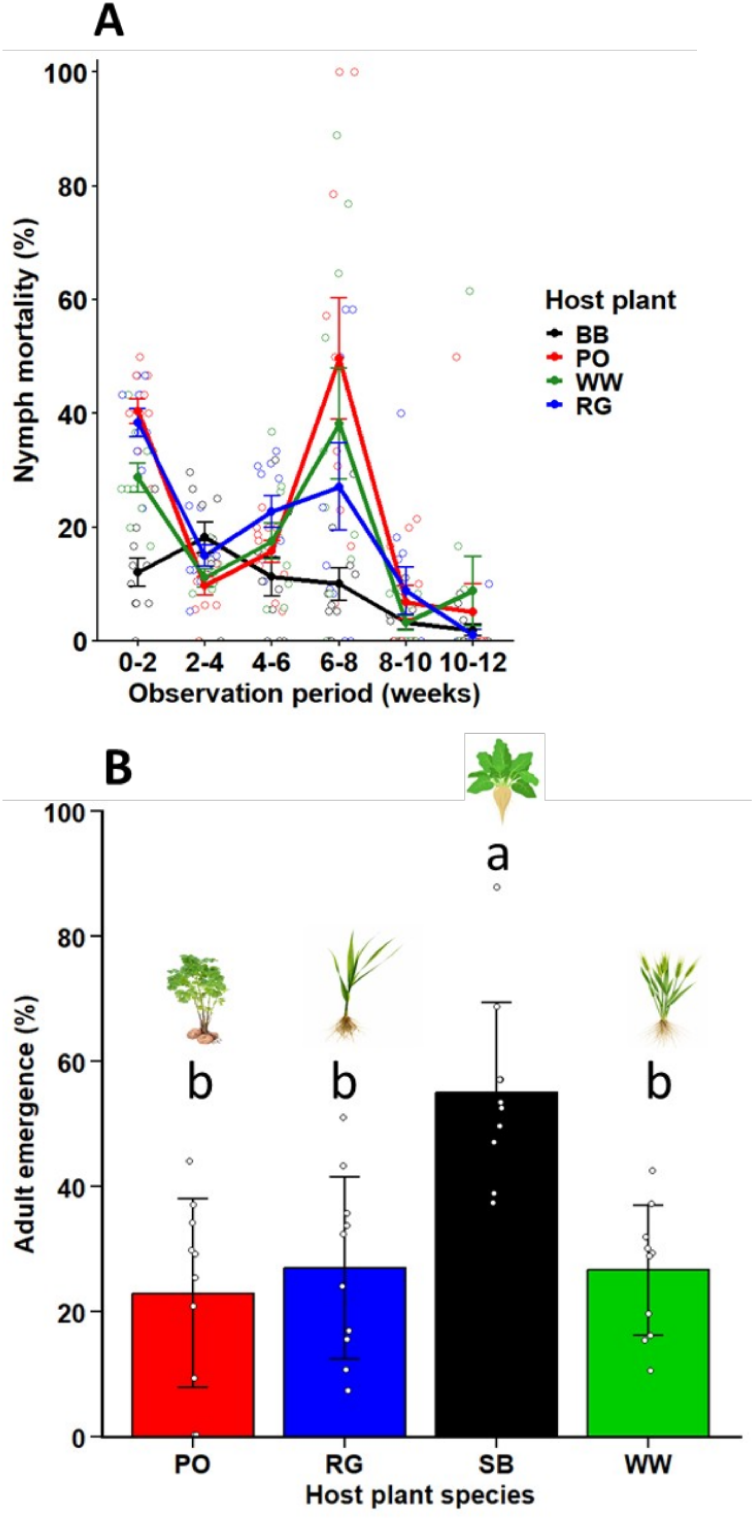
Nymphal mortality (mean ± SE) and adult emergence (mean ± SE) of P. leporinus on potato (PO), reed grass (RG), sugar beet (SB), and winter wheat (WW). Thirty second-instar nymphs were released per plant, with 10 replicate plants per host species. (A) Nymphal mortality during successive two-week intervals through week 12, expressed as a percentage of the nymphs alive at the start of each interval. Differences in mortality among host plants varied across intervals (host plant × interval interaction in a beta-binomial mixed model: χ^2^ = 57.23, P < 0.001). (B) Adult emergence, expressed as a percentage of the 30 nymphs initially released per plant. The first adults emerged at week 14. Adult emergence was higher on sugar beet than on each of the other three host plants (glm test: χ^2^ = 31.02, P < 0.001). Different letters indicate significant pairwise differences among host plants in panel B.

### Belowground responses to host plants

In the four-choice olfactometer test, nymphs showed no preference for either sugar beet, winter wheat or reed grass, but migrated less to the potato plants (glmm: χ^2^ = 8.20, P = 0.042; Fig. 5A). Migration into empty arms was consistently low across all combinations compared to arms containing a plant (sugar beet vs. potato: glmm: χ^2^ = 111.49, P < 0.001, Fig. 5B; sugar beet vs. winter wheat: glmm: χ^2^ = 78.68, P < 0.001, Fig. 5C; sugar beet vs. reed grass: glmm: χ^2^ = 74.77, P < 0.001, Fig. 5D), indicating that nymphs responded to plant presence. However, no preferential attraction toward any specific host species was observed.

**Figure 5:**
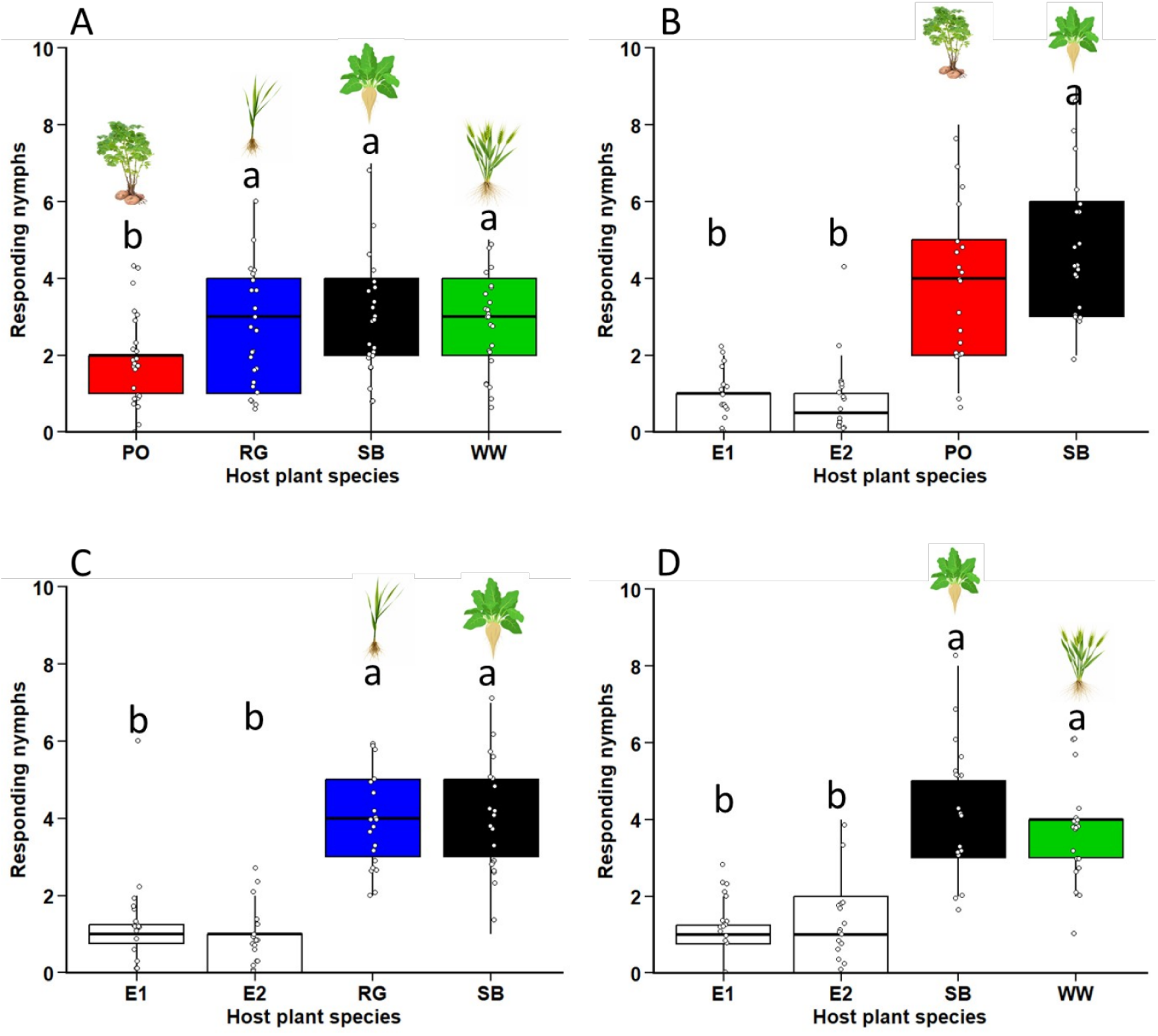
Responses of third-instar *P. leporinus* nymphs to plant roots in belowground olfactometer assays (10 nymphs per olfactometer; 25 replicates per assay). (A) In the four-choice assay, fewer nymphs responded to potato (PO) than to sugar beet (SB), winter wheat (WW), or reed grass (RG) (overall χ^2^=8.20, P=0.042). (B–D) In the paired-choice assays, sugar beet was tested against potato (B), winter wheat (C), or reed grass (D), with the remaining two arms left empty (arms were only filled with substrate, indicated as E1 and E2). More nymphs responded to each plant arm than to either empty arm, but responses did not differ significantly between the two plant arms (glmm: B, χ^2^=111.49; C, χ^2^=78.68; D, χ^2^=74.77; all P < 0.001). Different letters indicate significant differences among arms within each panel.

The reed grass recorded the lowest root biomass compared to other plant species (Kruskal-Wallis test: H _3_ = 12.73, P = 0.005, Fig. S3A), but winter wheat had the lowest CO_2_ concentration (Kruskal-Wallis test: H _3_ = 21.94, P < 0.001, Fig. S3B). Within-host Pearson correlation analyses of CO₂ concentration and plant weight detected no significant associations in sugar beet (r = –0.234, P = 0.402), reed grass (r = –0.098, P = 0.728), potato (r = –0.344, P = 0.209), or winter wheat (r = 0.238, P = 0.393; Fig. S3C).

## Discussion

Sugar beet was the most suitable of the four host plants tested. It supported the longest adult lifespan, the highest egg production and the highest nymphal survival. Nevertheless, nymphs developed into adults on potato, winter wheat and reed grass, and females that had previously fed on sugar beet laid eggs near all three alternative hosts. Thus, a plant’s suitability for *P. leporinus* appears to depend on the insect’s life stage and feeding history. This may be relevant for a species historically associated with reed grass (Anufriev & Emeljanov, 1988), whose agricultural life cycle involves sugar beet and winter cereals (Bressan et al., 2010) and which now also uses potato and carrot (Behrmann et al., 2023; Therhaag et al., 2024; Witczak et al., 2025).

Sugar beet was particularly favourable for adults: individuals transferred one day after emergence lived considerably longer on sugar beet than on the other plants, and only females on sugar beet laid eggs, as those on all other hosts died during the preoviposition period. This agrees with Pfitzer et al. (2022), who found shorter adult survival and no oviposition on wheat. Our study extends that comparison to potato and reed grass. Adults that had completed nymphal development on wheat from the third instar onwards, which reflects the situation in the field, still lived longest and reproduced only on sugar beet. Feeding on wheat during later nymphal development therefore did not remove the advantage of sugar beet for adults.

Prior adult feeding on sugar beet affected whether females laid eggs near alternative hosts. Females transferred after one or ten days died on the alternative hosts without oviposition, whereas some of those transferred after 15 days laid eggs, mostly as single, smaller egg batches. In our experiments, females maintained on sugar beet began laying eggs at approximately 17-18 days of adult age. This suggests that the contact with low-quality hosts, together with the absence of sugar beet, may have advanced the onset of oviposition on potato and winter wheat, although not on reed grass. This might be an adaptive strategy to account for the reduced longevity on alternative host plants. However, we did not examine ovarian development and cannot determine whether females carried mature eggs at transfer or completed egg maturation after the host plant switch. These results show that adult feeding history must be considered when assessing reproduction on different plants.

The choice experiments show that females may lay eggs near plants that do not support reproduction when they are the only adult food source. Although females laid more egg batches near sugar beet overall, they also laid eggs near each alternative host when sugar beet remained available. Therhaag et al. (2024) similarly found egg clutches near both sugar beet and potato after releasing females collected from a sugar beet field. In both studies, females could feed on sugar beet before laying eggs elsewhere. Finding eggs near a plant therefore does not, by itself, show that feeding on that plant supported egg production, and may instead reflect low selectivity in oviposition-site choice.

Nymphs developed into adults on all four plants, but survival and adult emergence were highest on sugar beet. Thus, under our experimental conditions, potato, wheat and reed grass supported nymphal development, although less successfully than sugar beet. Because the experiment began with second-instar nymphs previously fed on sugar beet, these findings do not establish whether newly hatched nymphs would perform similarly. Interestingly, mortality increased in only two of the six two-weeks intervals: directly after the host plant switch, which may indicate initial difficulties in adapting to the new food source, and between six and eight weeks after transfer. Pfitzer et al. (2024) found that maize supported older nymphs previously fed on sugar beet, whereas survival was much lower when maize was offered from the first instar. Following offspring from hatching would therefore be needed for a complete assessment of the alternative plants as developmental hosts.

Winter wheat is considered an important host for nymphs under field conditions. After sugar beet harvest, winter wheat is typically sown on the same fields, and its roots allow nymphs to feed and complete development before adults move to new sugar beet fields (Bressan et al., 2009; Pfitzer et al., 2024). In our experiment, however, adult emergence from winter wheat (27%) was much lower than from sugar beet (55%), and mortality in the two weeks after transfer was 29% on winter wheat compared with 12% on sugar beet. Pfitzer et al. (2022) reported that 56% of nymphs reared on wheat seedlings from hatching completed their development, and Pfitzer et al. (2024) found that 50% of third-instar nymphs transferred from sugar beet reached the adult stage on wheat seedlings. The lower emergence in our experiment may reflect differences in set-up (single nymphs on seedlings versus 30 nymphs per potted plant) or in the stage at transfer, and the early mortality peak suggests that the switch at the second instar may be costly, although we did not test this directly.

The low suitability of reed grass is noteworthy because *P. leporinus* was historically recorded on *Phragmites australis* (Anufriev & Emeljanov, 1988). However, finding adults on reed does not establish that it supports egg production or nymphal development, and the hosts of immature stages in natural ecosystems remain poorly understood (Pfitzer et al., 2022, 2024). Our insects also came from sugar beet fields and had been reared on sugar beet for several generations. We therefore cannot conclude that insects from wetland populations would perform similarly poorly on reed grass. Rearing history may have also influenced the ranking of all four plants. Comparisons with recently collected populations from different habitats would help determine how widely our results apply.

Our findings suggest a possible mechanism by which prior feeding on sugar beet may facilitate the use of additional crop hosts by P. leporinus. Females moving from sugar beet into neighbouring crops could retain the capacity to lay eggs, while the ability of nymphs to develop on alternative plants offers a potential pathway to subsequent establishment. Sugar beet may therefore contribute to the use of crops that are initially less suitable for adult survival and reproduction. This provides a plausible explanation for host-range expansion, rather than evidence of the historical sequence by which particular crops were colonized. Nevertheless, potato illustrates why lower experimental host suitability should not be equated with limited agricultural importance: approximately 39,000 ha of potato cultivation in Germany were classified as affected by bacterial potato tuber wilt, which is associated with pathogens transmitted by P. leporinus, in 2025 (Hausmann et al., 2026).

Nymphs did not consistently choose the plants on which they survived best. More nymphs entered plant-containing arms than empty arms, but sugar beet did not consistently receive the most nymphs. Bruno et al. (2026) similarly reported that host choice did not closely reflect nymphal performance: females and nymphs discriminated among some *Beta vulgaris* genotypes, even though nymphal survival, growth and instar development did not differ significantly. Their results show that nymphs can distinguish among plants, whereas our findings indicate that the final distribution does not necessarily favour the host supporting the highest survival. Root CO₂ concentrations also differed among hosts and were lowest in winter wheat (Fig. S3B), yet wheat attracted as many nymphs as sugar beet, so CO₂ alone does not appear to explain the distribution. Because nymphs could contact roots during our 24-hour assays, their final positions may reflect movement towards plants, responses after contact or retention near roots. The results therefore cannot be attributed to olfaction alone.

In conclusion, sugar beet supported the highest survival and reproduction, but the other plants supported particular parts of the life cycle. Prior feeding on sugar beet was associated with subsequent egg deposition near alternative hosts, suggesting a possible route to their colonization.

## Acknowledgements

We gratefully acknowledge the German Academic Exchange Service (DAAD) for providing financial support through a doctoral scholarship to the first author. Sincere thanks are also extended to Jonas Watterott and Jutta Schaper (University of Göttingen) for their valuable technical assistance and support throughout the experimental work.

