## Supplementary figures for "Sugar beet supports higher survival and reproduction of the SBR disease vector *Pentastiridius leporinus* L. (Hemiptera: Cixiidae) than three alternative host plants"

**Running title: Host suitability for *Pentastiridius leporinus***

Djima Koffi^1, *^, Ilka Vosteen^1,2^, Pamela Bruno^3^, Michael Rostás^1,*^

^1^Agricultural Entomology, Faculty of Agricultural Sciences, University of Göttingen, Göttingen, Germany;

^2^Phytopathology and Sustainable Crop Protection, Faculty for Agriculture, Civil and Environmental Engineering, University of Rostock, Rostock, Germany

^3^Agroscope, Plant Production Systems, Conthey, Switzerland

^*^Corresponding author: [djima.koffi@agr.uni-goettingen.de](mailto:djima.koffi@agr.uni-goettingen.de), [michael.rostas@uni-goettingen.de](mailto:michael.rostas@uni-goettingen.de)

**Supplementary Figures**

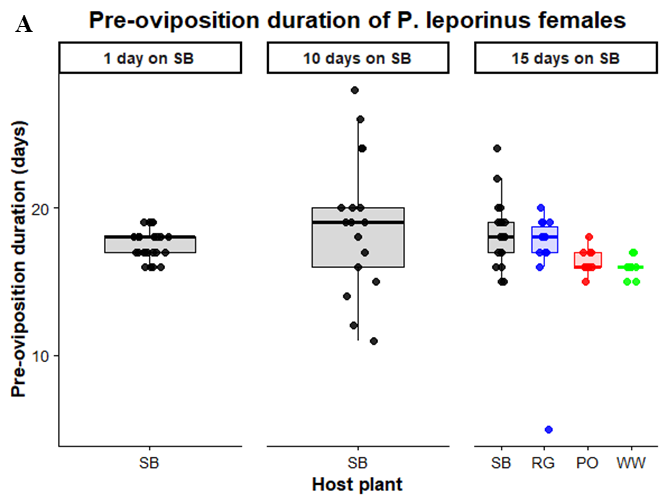

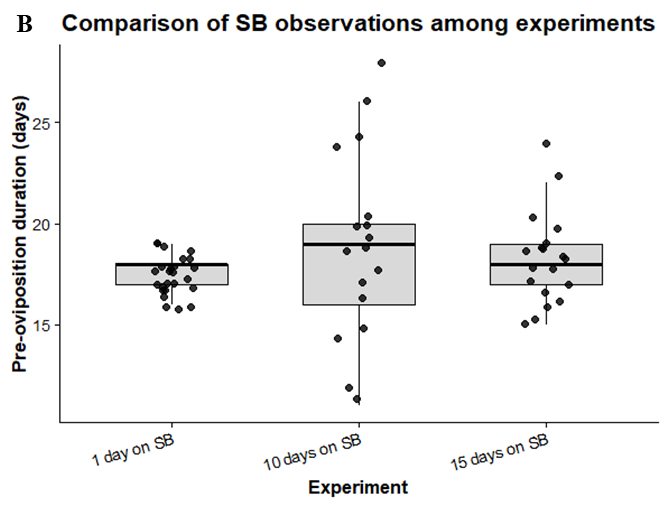

**Fig. S1:** Pre-oviposition patterns of *P. leporinus* females across experimental treatments. (A) Pre-oviposition duration (days) of females maintained on sugar beet (SB) for 1, 10, or 15 days, followed by exposure to different host plants: sugar beet (SB), reed grass (RG), potato (PO), and winter wheat (WW). (B) comparison of pre-oviposition duration among the three experimental groups (1, 10, and 15 days on SB); the difference was not statistically significant (P = 0.251).

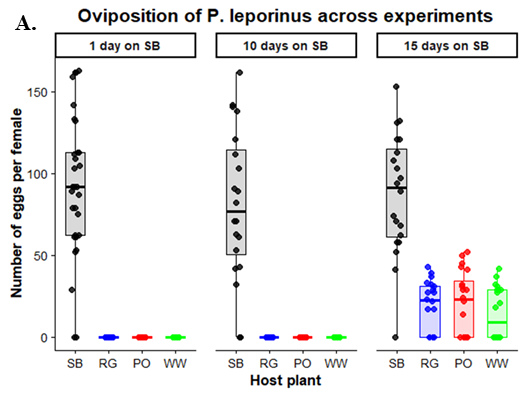

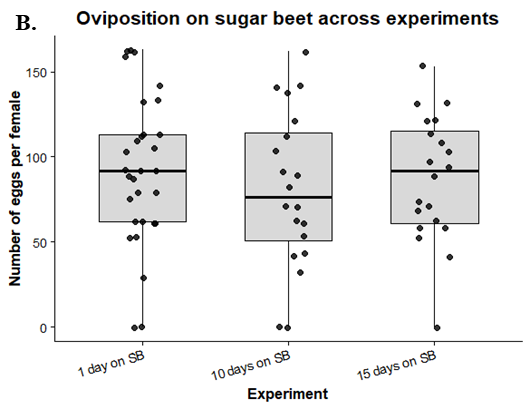

**Fig. S2:** Oviposition patterns of *P. leporinus* females across experimental treatments. (A) Number of eggs laid per female across host-plant treatments (sugar beet, SB; reed grass RG; potato, PO; and winter wheat WW) following 1, 10, or 15 days of prior exposure to sugar beet. (B) Number of eggs laid on sugar beet among the three experimental groups.

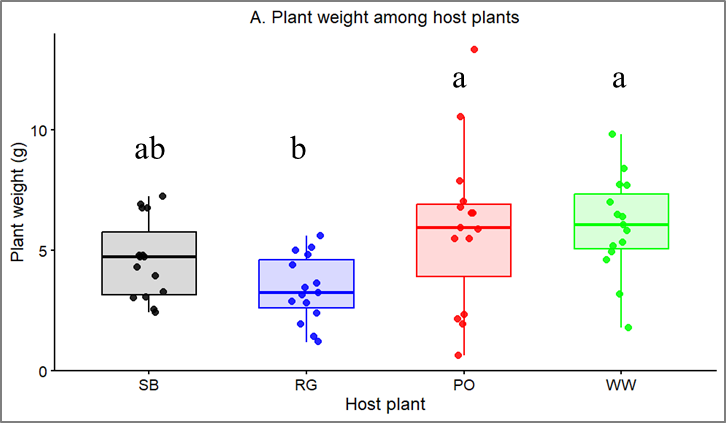

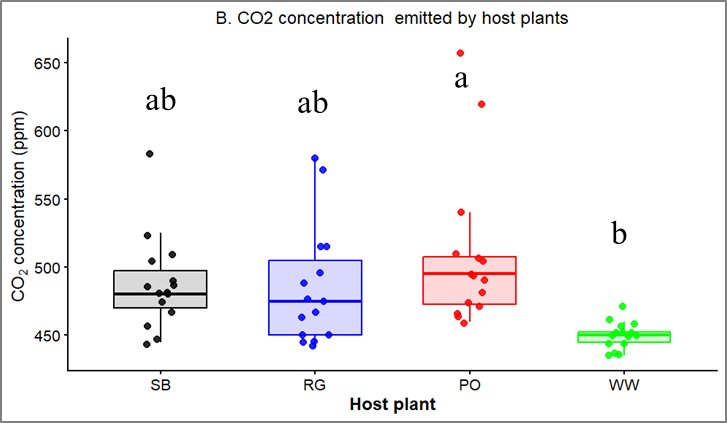

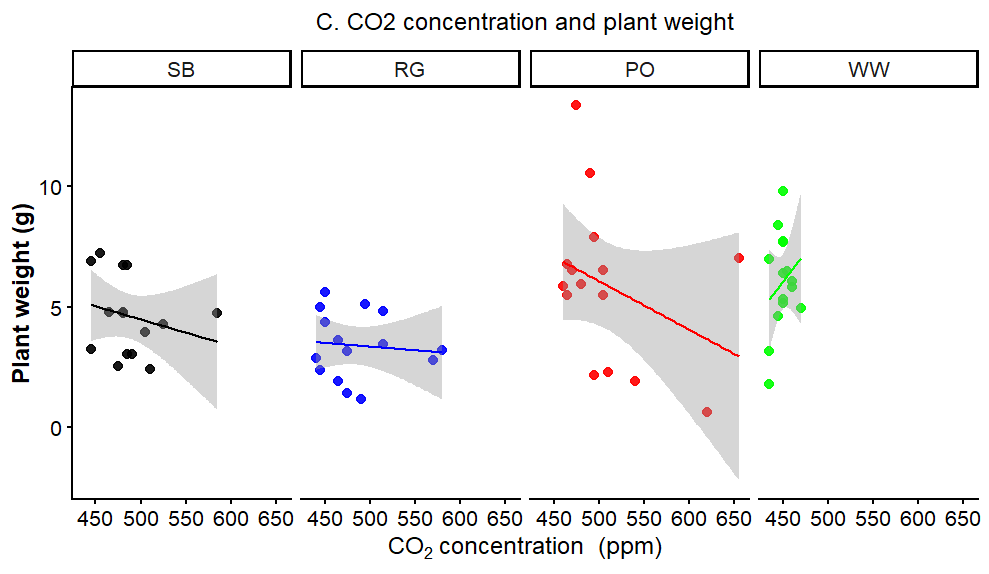

**Fig. S3:** Relationship between plant fresh weight and CO₂ concentration of *P. leporinus* host-plant species (n = 15). (A) Plant weight (g) and (B) CO₂ concentration (ppm) of sugar beet (SB), reed grass (RG), potato (PO) and winter wheat (WW). (C) Relationships between CO₂ concentration and plant weight across the four host plant species. Boxplots show the distribution of observations, with individual data points representing replicates. Different letters above the boxplots indicate significant differences among host plants based on post-hoc comparisons (P < 0.05). No significant correlations were detected between CO₂ concentration and plant weight across the host plants (C).
